# When does surveillance pay off for managing the spread of antimicrobial resistance?

**DOI:** 10.64898/2026.12.10.772955

**Authors:** Madeline G. Bursell, David A. Rasmussen

**Affiliations:** Bioinformatics Research Center, North Carolina State University, Raleigh, NC 27607; Department of Entomology and Plant Pathology, North Carolina State University, Raleigh, NC 27695

**Keywords:** antimicrobial resistance, optimal surveillance, reinforcement learning, value of information

## Abstract

Managing antimicrobial resistance is complicated by trade-offs between competing priorities. Increasing treatment may reduce disease prevalence in the short-term, but it also selects for resistant pathogens that may cause treatment to fail in the long term. The best strategy therefore depends on the evolutionary dynamics of resistance including the prevalence of resistance and how resistance affects pathogen fitness. However, both are usually uncertain and can only be learned through surveillance, which is a limited resource in most real-world settings. We combine fully and partially observed Markov decision processes with soft-actor-critic reinforcement learning to jointly optimize treatment and surveillance in an epi-evolutionary model of resistance to one drug. With perfect information, optimal treatment depends strongly on the fitness effects of resistance. When the cost of resistance is high, the optimal policy is to treat heavily and then stop once resistance is common, exploiting its cost. When prevalence must be learned, sampling increases with uncertainty but sampling a small fraction of infections is sufficient. However, the value of surveillance strongly depends on the fitness cost of resistance: jointly optimizing surveillance and treatment only keeps an additional 1% of hosts healthy relative to the optimal fixed treatment strategy when the cost is low, but an additional 40-80% when costs are high. When the fitness cost is unknown, learning it through surveillance beats the optimal fixed strategy by 18-28%. Surveillance is therefore most valuable when fitness costs are high but uncertain, which maximizes the potential for information to be leveraged into better treatment decisions.

## Introduction

Rising levels of resistance to antimicrobials calls for management strategies that are informed by and respond to the evolutionary dynamics of antimicrobial resistance (AMR). Mathematical models have have provided key insights such as when moderate treatment may be favored over aggressive treatment [1–3] and which multi-drug regimes are likely to work best [4–6]. However, optimal strategies are often highly context-dependent, especially with respect to our knowledge of key variables like the prevalence of resistance and how resistance affects pathogen fitness [6, 7]. Optimizing AMR management strategies therefore requires reliable, up-to-date information from pathogen surveillance to inform control strategies and monitor their effectiveness [8–10].

Deploying antimicrobial treatment involves a trade-off between short-term and long-term control. Higher treatment reduces disease in the short term but selects for resistance, so the effectiveness of antibiotics is a depletable common resource [11, 12]. Whether reducing usage will reverse or even slow the spread of resistance depends on the balance between the fitness benefit and cost of resistance [4]. While high fitness costs are one of the few levers of control that management strategies can exploit [13], the actual fitness costs of resistance appear to be highly variable in real-world settings [14–18].

Surveillance allows for treatment to respond to current levels of resistance, which is often more effective than a fixed strategy [6]. For example, rotating drugs in response to current resistance levels (i.e. informed switching), rather than on a fixed schedule, can strongly reduce resistance [5]. However, the cost of surveillance potentially draws resources away from disease control. Without an effective control lever, such as a fitness cost to resistance, the value of information gained through surveillance may not be worth its cost. Because surveillance and control are usually planned separately, few studies have considered the economic value of surveillance and how it can be used to inform optimal management strategies [19, 20].

Here we treat AMR management as a problem of dynamic control under uncertainty in which both treatment and surveillance are part of a sequential decision making decision. We formulate this model as a Markov decision process (MDP), which identifies the action that maximizes long-term rewards when decisions are made repeatedly through time [21, 22]. When resistance can only be observed by sampling, the problem becomes a partially observed MDP (POMDP), in which uncertainty is represented by a probabilistic belief state [23, 24]. We use soft-actor-critic reinforcement learning to jointly optimize surveillance and treatment in a stochastic epi-evolutionary model of resistance to a single drug. We first find optimal treatment levels with perfect information (Model 1). We then explore the value of surveillance by requiring the agent (i.e. the decision maker) to learn the frequency of resistance by sampling infections at a cost (Model 2), and finally to also learn the fitness cost of resistance (Model 3). We show that the value of surveillance depends mainly on the fitness cost of resistance, and that surveillance is most valuable when it is used to learn that cost.

## Results

The MDP models are built upon a classic epi-evolutionary XSR model in which a pathogen population evolves resistance to a single antimicrobial agent (Fig. 1). The XSR model consists of 6 compartments with susceptible hosts (*X*), hosts infected with the sensitive strain (*S*) or the resistant strain (*R*), each divided into a treated (*T* ) or untreated (*U* ) state. The state of the MDP evolves according to the simulated dynamics of the XSR model. The decision-maker, or RL agent, chooses an action that determines the fraction of the population that receives treatment at each decision time point. The overall goal of the agent is to optimize the treatment policy to maximize long-term expected rewards, which here are defined in terms of the total number of healthy hosts through time. Our models do not consider the benefits of treatment to individual hosts in terms of reduced morbidity or mortality as we are primarily interested in managing AMR evolution at the population level.

**Fig. 1.**
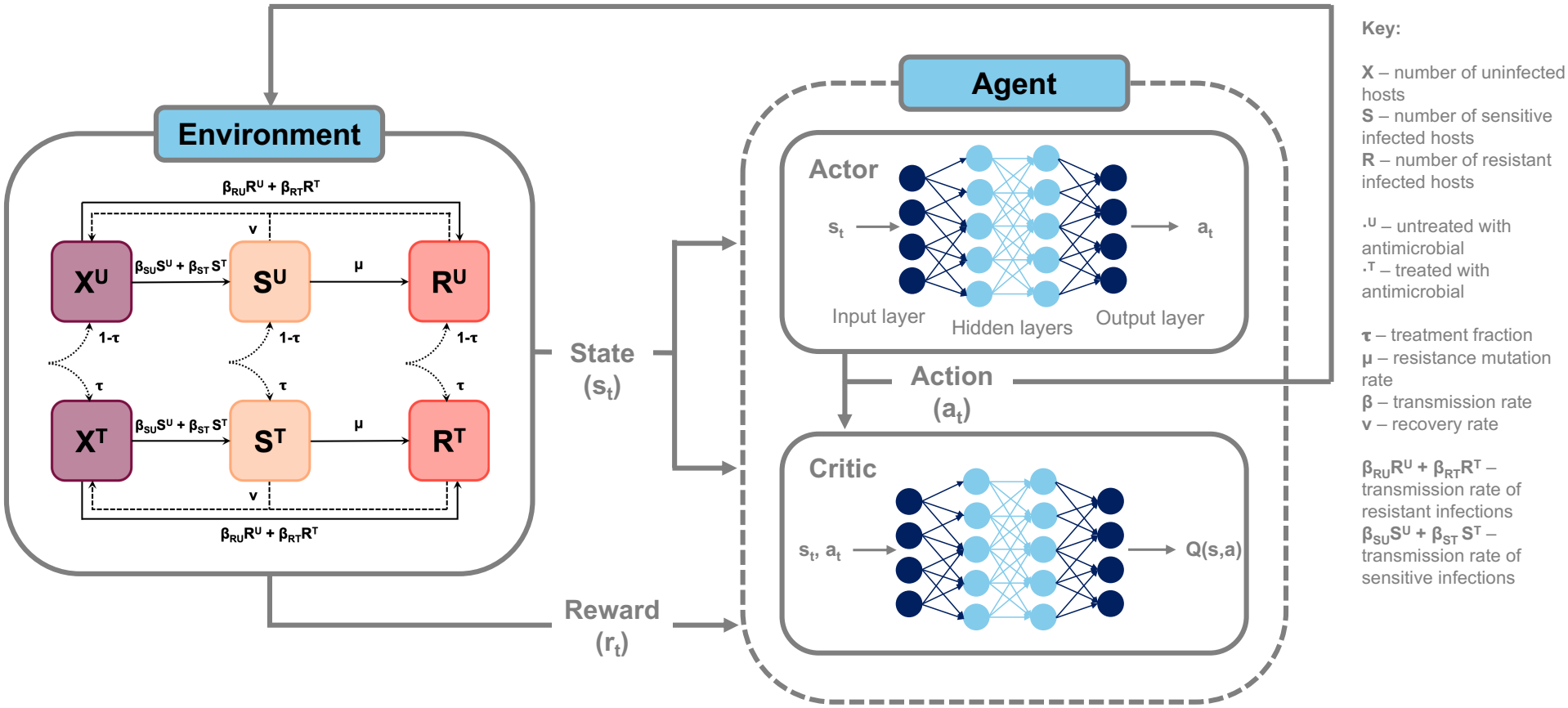
Schematic of our soft actor-critic (SAC) reinforcement learning framework. The agent, consisting of actor and critic deep neural networks, interacts with its environment via actions (*a_t_*) at each time *t*. The observed state (*s_t_*) of the environment and the reward (*r_t_*) are returned to the agent. The actor takes the state as input and returns an action. The critics (Q-networks) receive the state and the action chosen by the actor as input and output the expected reward or Q-value *Q*(*s, a*) of taking that action given the state. These Q-values are then used to train the actor model to learn the optimal policy. The environment is a classic XSR model which simulates how antimicrobial resistance evolves and spreads through a host population. The agent makes actions relating to sampling and treatment intensity in the environment and the simulation is allowed to progress by 5 time steps (infectious generations) in between actions.

### Optimal Fixed Treatment Strategies

We first use a deterministic version of our XSR model to explore optimal fixed (time-invariant) treatment strategies before using a stochastic version of the model to explore dynamic treatment strategies. The fitness benefit (*f_b_*) quantifies the selective advantage of the resistant strain in treated hosts, while the fitness cost (*f_c_*) quantifies the selective disadvantage of the resistant strain in untreated hosts. The optimal fixed treatment levels generally depend on both the fitness benefit and cost of resistance to the pathogen (Fig. 2A). Higher treatment levels are generally optimal when either the fitness cost is high or the fitness benefits are low, such that overall the optimal treatment level decreases the larger the net fitness advantage of resistance (fitness benefit minus cost).

**Fig. 2.**
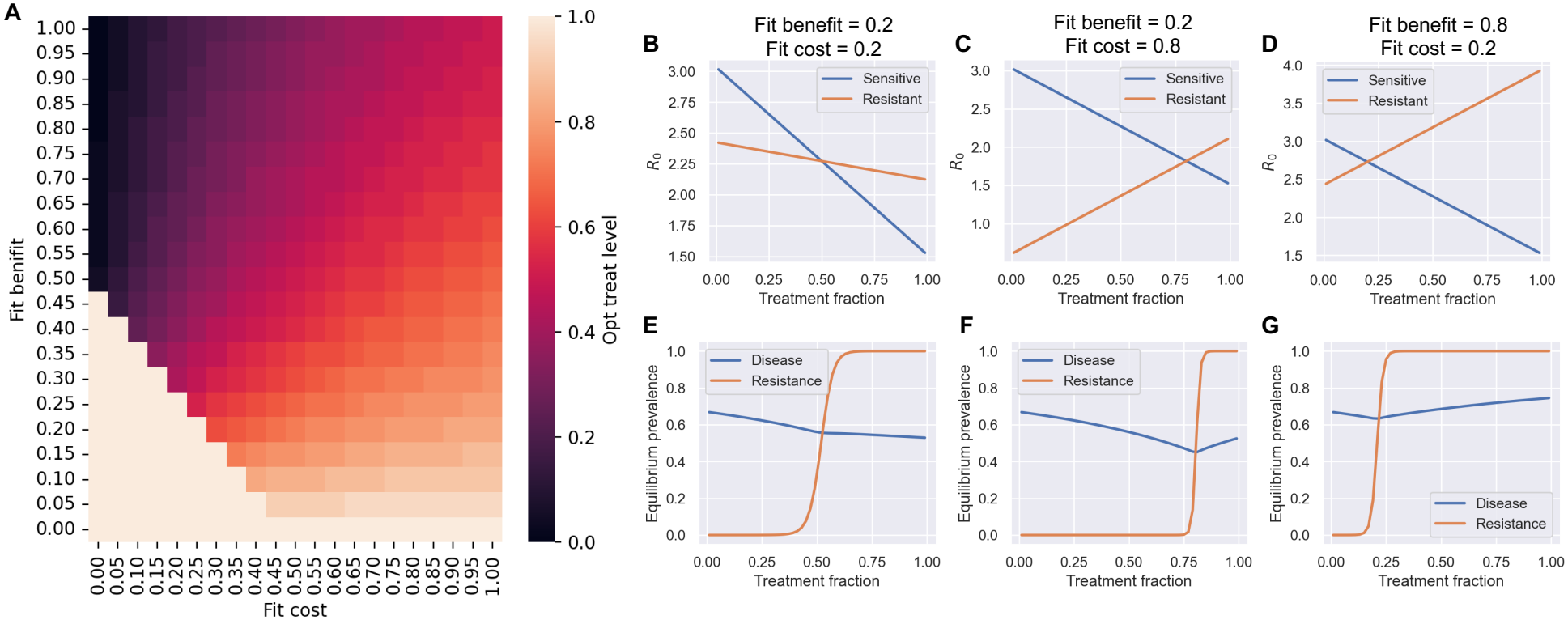
Optimal fixed treatment strategies under the XSR model. **(A)** Optimal treatment levels depend on the trade-off between the fitness cost and benefit of resistance. **(B–D)** The basic reproductive numbers of the sensitive (*R*_0_*^S^*) and resistant (*R*_0_*^R^*) strains as a function of the treatment level. The point at which *R*_0_*^R^* = *R*_0_*^S^* determines the treatment level at which the resistant strain will outcompete the sensitive strain. **(E–G)** The prevalence of disease and resistance at equilibrium. The point at which *R*_0_*^R^* = *R*_0_*^S^* also minimizes disease prevalence and therefore maximizes long-term rewards in terms of the average number of healthy individuals through time.

What level of treatment is optimal can be understood by considering how the relative fitness of the sensitive versus resistant strain changes as a function of the treatment level (Fig. 2B–D). Here, we quantify the fitness of each strain in terms of their strain-specific basic reproductive numbers, ℛ_0_*^S^* and ℛ_0_*^R^*. If both the fitness benefit and cost of resistance are very low, both ℛ_0_*^S^* and ℛ_0_*^R^* decrease linearly with treatment rate (Fig. 2B). In this fitness regime, the optimal strategy is to treat everyone since maximizing treatment will minimize long-term (i.e. equilibrium) disease prevalence even if resistance goes to fixation (Fig. 2E). When the fitness effects of resistance are larger, ℛ_0_*^R^* increases linearly with treatment levels while ℛ_0_*^S^* decreases (Fig. 2C–D). In this regime, intermediate treatment levels are optimal as they minimize long-term disease prevalence (Fig. 2F–G). The exact level of optimal treatment is determined by where ℛ_0_*^R^* overtakes ℛ_0_*^S^*, as this point minimizes the overall ℛ_0_ of the pathogen and therefore also long-term disease prevalence.

### Optimal Dynamic Treatment Strategies with Perfect Information

We next consider a stochastic version of the XSR model in which the agent chooses a treatment level dynamically based on perfect information about the frequency of resistance. Time is scaled relative to the average duration of infection (i.e. an infectious generation) and we assume a fixed host population size of *N* = 1,000. We identify optimal dynamic policies using a soft actor-critic (SAC) agent to learn a Q-value function that approximates the expected long-term reward of each state–action pair; the action with the highest Q-value in each state defines the learned policy. We then compare the rewards gained under the optimal dynamic strategy against the optimal fixed treatment level. To ensure the strategies learned by SAC are truly optimal, we compare the policies learned by SAC against policies found by value iteration, a classic dynamic programming algorithm (see *Materials and Methods*). The policies learned by SAC closely match the optimal policies from value iteration in most states in all three fitness regimes (Fig. 3A–C).

**Fig. 3.**
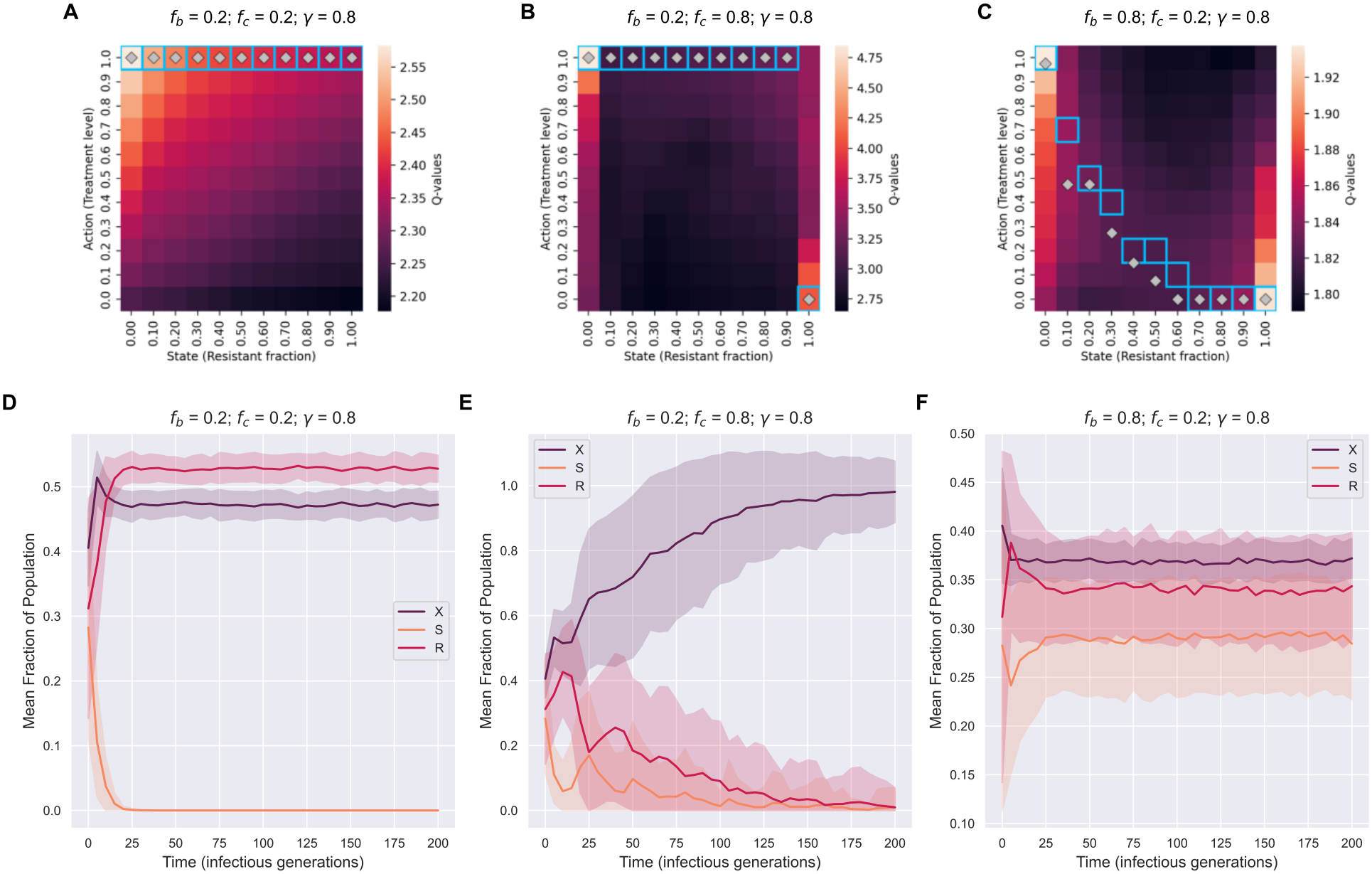
**Optimal dynamic treatment strategies under the XSR model** for three combinations of the fitness cost (*f_c_*) and benefit (*f_b_*) of resistance, with discount factor *γ* = 0.8 and treatment decisions every 5 infectious generations. **(A–C)** Expected long-term reward (Q-value) of each action (treatment level) in each state (frequency of resistance among infections), as learned by the soft actor-critic (SAC) agent. In each state, the action with the highest learned Q-value is outlined in blue; silver diamonds show the optimal action identified by value iteration. **(D–F)** Fraction of the population in the *X*, *S* and *R* compartments when the learned policy is applied, averaged over 100 post-training episodes of 200 infectious generations. Solid lines show the mean, and shaded bands show *±*1 standard deviation.

The optimal dynamic strategies depend strongly on the fitness effects of resistance. When both the cost and the benefit of resistance are low (*f_c_* = *f_b_*= 0.2), the optimal strategy is to treat everyone, regardless of the frequency of resistance (Fig. 3A). Dynamic and fixed strategies therefore converge: both treat all hosts and both earn a time-averaged reward of 0.474 (*Supplementary Information*, Table S1), which under our reward function equals the average fraction of healthy individuals through time.

When the cost of resistance is instead high relative to its benefit (*f_c_* = 0.8, *f_b_* = 0.2), the optimal strategy is to treat everyone until the resistant strain reaches fixation and then stop treating (Fig. 3B), which we call the *treat-then-stop* strategy. Once the sensitive strain has been eliminated, treatment provides no further benefit for disease control, and the high cost of resistance can be exploited by stopping treatment entirely to drive the resistant pathogen extinct (Fig. 3E). Accordingly, the highest Q-values occur either when resistance is absent and treatment can be used to control the sensitive strain, or when the resistant strain has reached fixation. The replicate shown in Fig. 3B eliminates the infection and earns an average reward of 0.876, about 59% more than the optimal fixed strategy (0.551), although not all replicates find this strategy. Deliberately selecting for resistance can therefore pay off in the long term if minimizing disease prevalence is the goal.

When the cost of resistance is low relative to its benefit (*f_c_* = 0.2, *f_b_* = 0.8), the optimal strategy is to treat everyone while resistance is absent, reduce treatment steadily as resistance increases, and stop treating once resistance is common (Fig. 3C). The highest Q-values occur when resistance is absent, so the policy limits treatment as resistance increases in order to keep resistance at low frequencies. Averaged over time, however, the dynamic treatment level (0.19) is close to the optimal fixed level (0.2), and the dynamic strategy improves the average reward only marginally over the fixed strategy (0.370 vs. 0.368, a 0.5% improvement).

The value of dynamic treatment also depends on the present value of future rewards, which we quantify in terms of a discount factor *γ* such that the reward received for keeping an individual healthy *k* time steps in the future is only worth *γ^k^* times its present value. When future rewards are discounted strongly (*γ ≤* 0.4), dynamic treatment gains little over fixed treatment: 0.3–0.5% when the cost of resistance is low and 1.5–1.8% when it is high (*Supplementary Information*, Table S1). When future rewards are weighted more heavily (*γ ≥* 0.6), dynamic treatment becomes more valuable in both fitness regimes, although only one or two of five replicates learn the treat-then-stop strategy when the cost of resistance is high (*Supplementary Information*, Table S1 and Text S1).

Together, these results show that how much rewards increase under dynamic relative to fixed treatment strategies depends on the fitness effects of resistance: nothing is gained when both the cost and the benefit of resistance are low, modest gains occur when the cost is low and the benefit is high, and large gains occur when the cost is high, where the treat-then-stop strategy can eliminate the pathogen.

### Jointly Optimizing Surveillance and Treatment with Partial Information on Resistance

So far we have assumed that the agent receives perfect information about the frequency of resistance *ρ_t_* to inform its treatment decisions (Model 1). We now consider a scenario in which active surveillance is required to determine the frequency of resistance, for example by sampling infected individuals and genotyping the infecting pathogen. The agent therefore only receives a noisy observation of *ρ_t_* due to sampling error. This results in a partially observed Markov decision process (POMDP) in which the agent’s knowledge of the frequency of resistance is represented as a *belief state*, a probability distribution over possible values of *ρ_t_*, which is updated after each round of sampling [23, 24] (Model 2; see *Materials and Methods*). At each decision time the agent chooses both a treatment fraction and a surveillance fraction and pays a cost *ω* times the surveillance fraction. Here *ω* is the cost of sampling all infected individuals relative to the maximum reward per decision interval (no individuals infected).

We reasoned that surveillance would be most valuable when the optimal treatment depends strongly on the frequency of resistance. We therefore focus on a low fitness cost and high fitness benefit of resistance (*f_c_* = 0.2, *f_b_* = 0.8), where, with perfect information, the optimal treatment level falls from 0.85 when resistance is absent to 0.02 when resistance is fixed (Fig. 4A). We trained five independent agents for each of eight sampling costs (*ω* from 0 to 0.4).

**Fig. 4.**
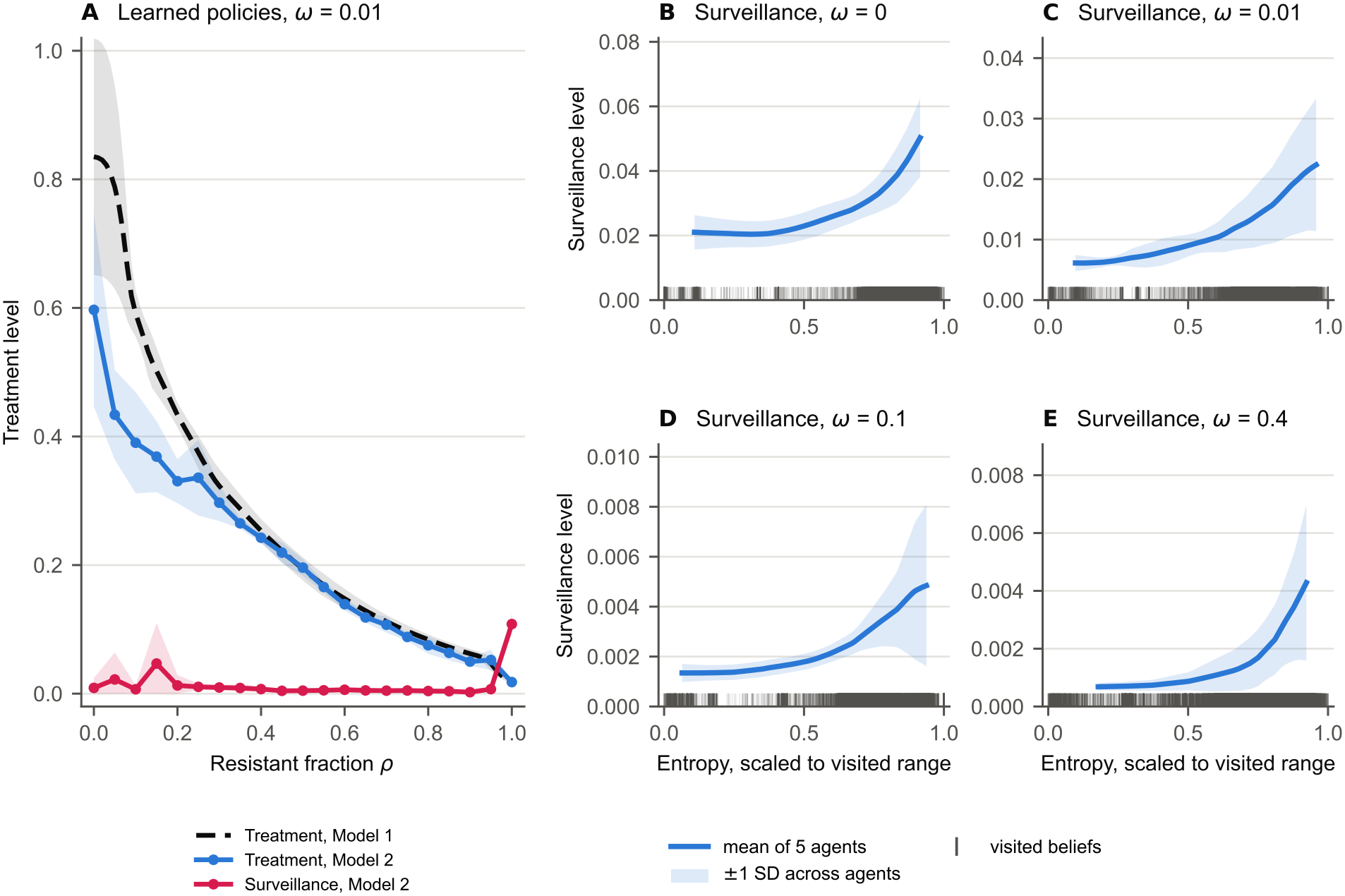
Optimal surveillance under partial information (*f_c_*= 0.2, *f_b_*= 0.8). **(A)** Treatment level learned with perfect information on the resistant fraction (Model 1; dashed black line) and treatment level (blue) and surveillance level (red; fraction of infected individuals sampled, plotted on the same vertical axis) learned under partial information (Model 2), at sampling cost *ω* = 0.01, for a belief concentrated at each resistant fraction *ρ*. Lines are means over five independently trained agents and shaded bands are *±*1 standard deviation across agents. **(B–E)** Surveillance levels as a function of belief uncertainty (normalized Shannon entropy, rescaled for each agent) at four sampling costs, for beliefs made progressively more uncertain without changing their mean (*Supplementary Information*, Text S2). Lines and bands as in (A); tick marks show the entropy of beliefs visited in evaluation. The vertical axes differ between panels.

Low levels of surveillance is generally optimal, and levels decrease as sampling becomes more costly (Fig. 4B–E; *Supplementary Information*, Table S2). Even when surveillance is free (*ω* = 0), only about 4% of infected individuals are sampled, because small numbers of samples from hundreds of infections already estimate *ρ_t_* well. Sampling falls to 1.5% at *ω* = 0.01 and 0.14% at *ω* = 0.4, but never stops entirely. Surveillance also increases with uncertainty. When we made the agents’ beliefs more uncertain without changing their mean (the agent’s best estimate of *ρ_t_*), surveillance increased at every sampling cost (Fig. 4B–E). Similarly, agents sample most at the start of each episode, when their belief is uniform, especially at high sampling costs (*Supplementary Information*, Fig. S1).

How much is surveillance worth in terms of keeping individuals healthy? At seven of the eight sampling costs, the net reward (reward minus cost) keeps an additional 0.2–0.3% of the population healthy compared with the optimal fixed treatment (*Supplementary Information*, Table S2), which is indistinguishable from the gain of the perfect-information agent (0.2%) at most sampling costs. The total cost of sampling is small (at most 0.0005) because sampling even a small fraction of individuals provides sufficient information, and the net gain is positive for all five agents at every sampling cost except one agent at *ω* = 0.2 (*Supplementary Information*, Text S1). Surveillance is therefore cheap enough to be worthwhile, but in this fitness regime the optimal fixed treatment is already close to what a dynamic strategy can achieve, so surveillance adds little value.

To test how general this is, we repeated the analysis across fitness costs and benefits of resistance ranging from 0 to 0.8 (*ω* = 0.01; five agents per combination; Fig. 5). The value of surveillance depends mainly on the fitness cost, and to a lesser extent the fitness benefit of resistance. At a low fitness cost (*f_c_ ≤* 0.2) or no fitness benefit (*f_b_* = 0), learned strategies gain almost nothing over the optimal fixed treatment strategy (net gain *−*0.004 to 0.010) and sample less than 6% of infected individuals. At a high fitness cost (*f_c_ ≥* 0.6) and a fitness benefit of at least 0.2, the reward gained through surveillance is 40–80% higher than the fixed strategy’s reward and agents sample more (up to 69%; Fig. 5C; *Supplementary Information*, Fig. S2). However, sampling declines when the fitness costs and benefits are both high, likely due to the extreme volatility of the rewards gained through surveillance in this regime. Agents also disagree most at *f_c_* = 0.8: with *f_b_ ≥* 0.2, the variance of the gain between agents (4 *×* 10*^−^*^3^ to 1.3 *×* 10*^−^*^2^) is at least five times higher than at any lower fitness cost (Fig. 5B).

**Fig. 5.**
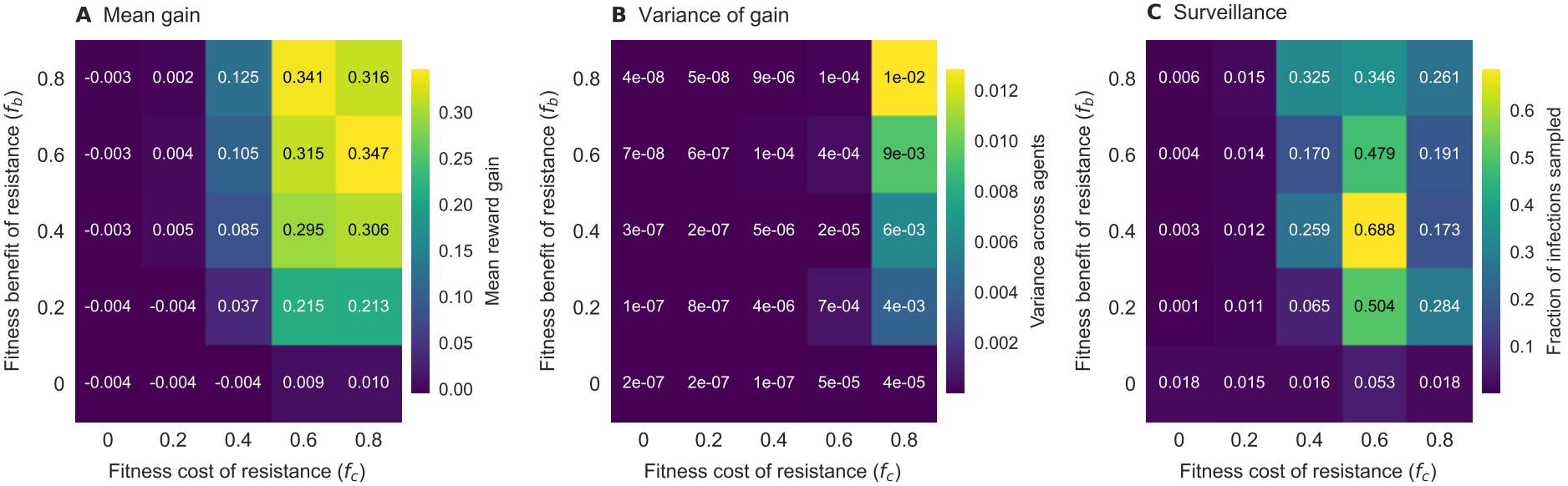
Value of information gained from surveillance and dynamic treatment across fitness costs and benefits of resistance. For each combination of the fitness cost (*f_c_*) and fitness benefit (*f_b_*) of resistance, five independently trained agents (sampling cost *ω* = 0.01) were each compared with the equilibrium-optimal fixed treatment rate for that combination, which uses no surveillance, on the same 100 seeded stochastic simulations. **(A)** Mean reward gain over the five agents: the reward of the learned policy, net of the cost of sampling, minus the reward of the fixed treatment, per decision interval. **(B)** Variance of the gain between the five agents. **(C)** Mean fraction of infected individuals sampled. The color scale differs between panels.

We therefore conclude that while relatively low levels of surveillance are required to estimate the fraction of resistance, the value of surveillance strongly depends on the fitness cost of resistance: the value is low when the cost of resistance is low and the optimal fixed treatment is already near-optimal, and large when resistance is costly and there is more to be gained from treating dynamically. Because the fitness effects of resistance are rarely known in advance, we next extend our POMDP to consider uncertainty about the fitness cost of resistance.

### Jointly Optimizing Surveillance and Treatment with Partial Information on the Fitness Cost of Resistance

We now consider a second POMDP (Model 3) where the agent also holds a belief about the fitness cost of resistance (*f_c_*), alongside its belief about the fraction of resistance (*ρ*). We focus on the cost of resistance as this is generally one of the few attributes of AMR pathogens that can be leveraged into effective control [13]. The agent updates its belief about *f_c_* based on the observed change in the frequency of resistance between samples, assuming logistic growth as is common in genomic epidemiology [25, 26] (see *Materials and Methods*). Unlike Models 1 and 2, Model 3 draws a new true fitness cost *f_c_* at the start of each episode, so a single agent must perform well across the full range of fitness costs; the fitness benefit is fixed at *f_b_* = 0.5. To quantify the value of information gained about the fitness cost through surveillance, we compare the rewards gained under Model 3 with those gained under the same model with no belief about the fitness cost of resistance. As a baseline, we use a fixed treatment strategy that, in each epidemic, applies the optimal fixed treatment level that is optimal at that epidemic’s true fitness cost (Fig. 2A).

Learning the fitness cost of resistance through surveillance improves performance at every sampling cost (Table 1). The full model beats the optimal fixed treatment at every sampling cost, in every replicate (gain +0.075 to +0.117, or 18–28% of the fixed treatment’s reward). Removing the fitness-cost belief lowers these gains to between +0.008 and +0.056 (2–13%), and at the highest sampling cost (*ω* = 0.4) only 2 of 5 replicates without the belief significantly outperform the fixed treatment, compared with all 5 for the full model.

**Table 1.** Model 3 compared with the same model without the fitness-cost belief, at four sampling costs ω.

| *ω* | Reward | Gain over fixed | Agents above fixed | Fraction sampled | Gain, *f<sub>c</sub>* ≥ 0.7 |
|---|---|---|---|---|---|
| **Model 3, full** |  |  |  |  |  |
| 0 | 0.541 (0.030) | +0.117 (0.014) | 5/5 | 0.168 (0.096) | +0.270 (0.036) |
| 0.01 | 0.506 (0.032) | +0.082 (0.014) | 5/5 | 0.124 (0.037) | +0.184 (0.025) |
| 0.1 | 0.500 (0.025) | +0.075 (0.011) | 5/5 | 0.029 (0.018) | +0.127 (0.036) |
| 0.4 | 0.537 (0.033) | +0.112 (0.015) | 5/5 | 0.007 (0.004) | +0.263 (0.039) |
| **Model 3 without** *f<sub>c</sub>* **belief** |  |  |  |  |  |
| 0 | 0.465 (0.022) | +0.041 (0.010) | 4/5 | 0.062 (0.039) | +0.050 (0.022) |
| 0.01 | 0.461 (0.038) | +0.037 (0.017) | 4/5 | 0.053 (0.050) | +0.013 (0.022) |
| 0.1 | 0.480 (0.032) | +0.056 (0.014) | 5/5 | 0.003 (0.002) | +0.113 (0.031) |
| 0.4 | 0.433 (0.014) | +0.008 (0.006) | 2/5 | 0.002 (0.002) | +0.001 (0.006) |

Rewards and gains are per decision and net of the sampling cost. Gain over fixed is relative to the equilibrium-optimal fixed treatment for each epidemic’s true *f<sub>c</sub>* (reward 0.424), evaluated on the same seeded epidemics. Agents above fixed: number of the 5 agents whose gain is positive with 95% confidence. Gain, *f<sub>c</sub>* ≥ 0.7: gain restricted to epidemics with *f<sub>c</sub>* ≥ 0.7. Values are means over 5 agents (SD in parentheses for reward and fraction sampled; SE for gains).

The benefit of learning fitness costs is concentrated in epidemics where resistance is costly (Fig. 6C). When the true fitness cost is low (*f_c_ ≤* 0.4), the learned and fixed policies earn almost the same reward, with or without information on fitness costs. As *f_c_* increases, the full model pulls steadily ahead of the fixed treatment, while the model without the fitness cost belief state gains less and, at *ω* = 0.01, loses its advantage at the highest fitness costs.

**Fig. 6.**
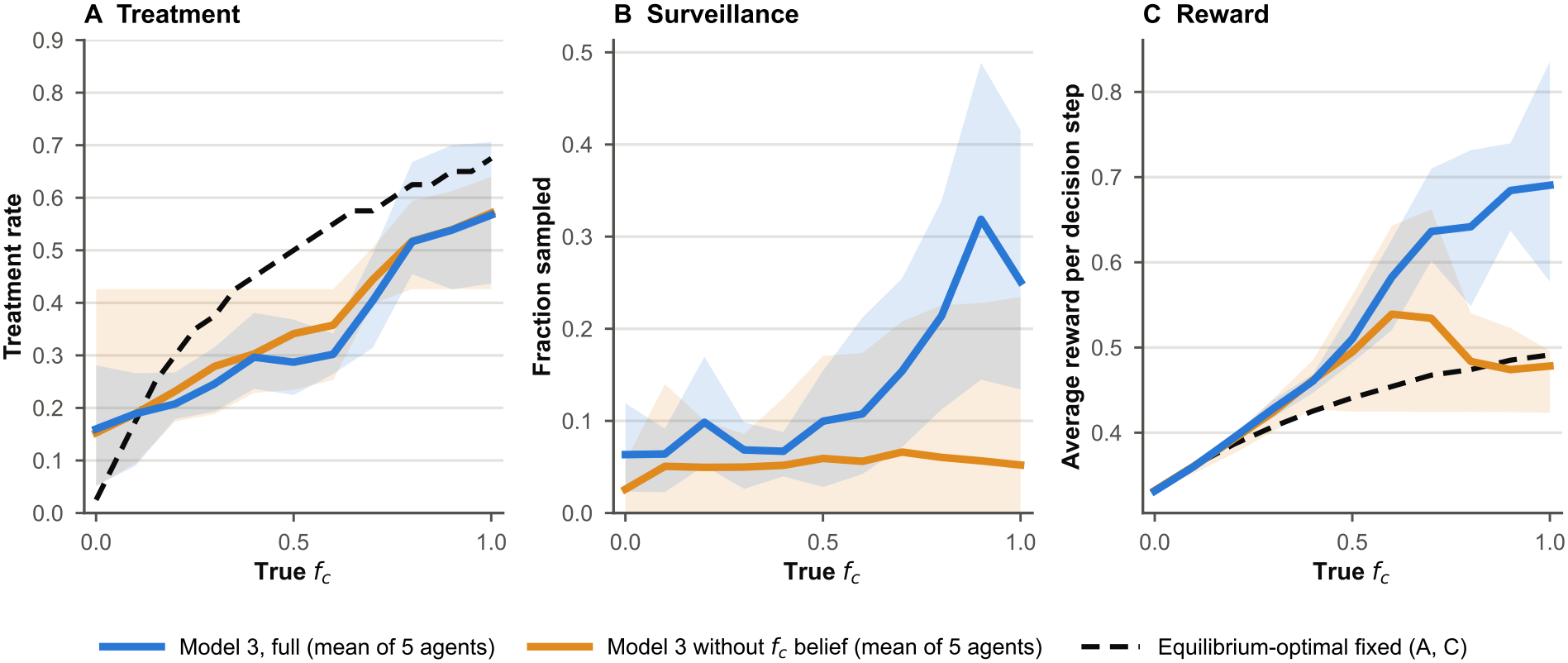
Learned policies of Model 3 at sampling cost *ω* = 0.01, with and without the fitness-cost belief, against the true fitness cost of resistance *f_c_* of each epidemic. **(A)** Treatment rate. **(B)** Fraction of infections sampled. **(C)** Average reward per decision step, net of the sampling cost. Blue lines show full Model 3, which tracks beliefs about both the resistant fraction and *f_c_*; orange lines show the same model with the *f_c_* belief removed from the agent’s input. Lines are means over 5 independently trained agents and shaded bands show the range across agents. Dashed black lines show the equilibrium-optimal fixed treatment for each true *f_c_* (A) and the reward it earns (C); the fixed policy samples nothing and pays no sampling cost. All agents were evaluated on the same seeded stochastic epidemics.

The full model and the model without the fitness-cost belief choose similar average treatment rates (Fig. 6A), so the advantage of the full model must come from adjusting treatment to the information it gains, rather than from treating more overall. The full model also samples more, especially when resistance is costly (about 30% versus 5% of infections at *f_c_* = 0.9 and *ω* = 0.01; Fig. 6B; Table 1), but sampling more is not what drives its advantage: at the highest sampling cost (*ω* = 0.4), both models sample less than 1% of infections, yet the full model still gains far more over fixed treatment (+0.112 versus +0.008). Tracking the fitness cost therefore lets the agent make better use of the information it gathers.

Together, these results suggest that learning the fitness cost of resistance through surveillance is valuable, especially when resistance is costly. This is where the full model gains the most over both fixed treatment and the model without the fitness-cost belief.

## Discussion

Previous modeling work has extensively explored how antimicrobial treatment can be optimized to manage AMR evolution [27–30]. This work has revealed that optimal strategies are often context-dependent and sensitive to uncertainties surrounding the evolutionary dynamics of resistance. We therefore considered jointly optimizing surveillance and treatment with reinforcement learning such that treatment strategies can dynamically respond to the information gained through surveillance. Overall, our results show that surveillance is valuable only when what it reveals changes the best treatment strategy, which in our model depends strongly on the fitness cost of resistance. With perfect information (Model 1), the optimal policy depends strongly on the fitness cost and benefit of resistance, and dynamic policies gained little over optimal fixed treatment levels, especially when future rewards are heavily discounted (low *γ*). For Model 2, when the cost of resistance is low, surveillance only increases rewards slightly (an additional 0.2–0.3% of the population kept healthy). When the cost is high, surveillance and dynamic treatment together keep an additional 21–35% of the population healthy, 40–80% more than the optimal fixed treatment level. When the fitness cost itself is unknown (Model 3), agents that learn the fitness cost through surveillance beat the optimal fixed treatment strategies by 18–28%, compared with 2–13% for agents that track only the frequency of resistance.

Our results suggest that the fitness cost of resistance, not just its prevalence, determines whether dynamic treatment strategies pay off. When the cost is high, the optimal treat-then-stop strategy deliberately selects for resistance and then exploits the cost by withdrawing treatment (Fig. 3E). This is an extreme form of the classic proposal to reverse resistance by reducing drug use [13] and only works because the fitness cost is fixed through time. This shift towards aggressive strategies as costs increase mirrors theoretical results for optimal dosing within hosts where moderate treatment is favored when competition is strong (low fitness costs) but aggressive treatment is favored when competition is weak (high fitness costs) [1, 2]. Whether a treat-then-stop strategy would ultimately be effective in real-world settings would depend on whether pathogens can evolve to offset these fitness costs through compensatory mutations [13].

Surveillance is only valuable if the information gained can be leveraged into better control. When the cost of resistance is low, the optimal fixed treatment level performs nearly as well as the optimal dynamic strategy, so surveillance provides little advantage. When fitness effects are unknown, surveillance becomes more valuable because tracking changes in resistance levels as treatment levels vary through time can be used to learn these fitness effects: agents that tracked a belief about the fitness cost sampled more when resistance was costly, which is where they gained the most over fixed treatment (Fig. 6B–C). Genomic surveillance may therefore be as valuable for estimating the fitness effects of resistance as for tracking its prevalence. The few other studies that have considered the economic value of fitness information likewise show that determining fitness effects is essential to identifying optimal resistance management strategies [12, 31].

Our model is deliberately simple. We considered a single drug, with irreversible mutation from sensitive to resistant, in a small well-mixed population. Additionally, our reward function only considers the number of healthy host-days. It does not reward for health benefits to individual hosts or for minimizing resistance directly, and imposes no ethical constraints on withholding treatment. Our reward function may therefore not be clinically relevant for human pathogens, but is relevant in many agricultural settings where antimicrobials are used primarily for disease control. Finally, RL policies are approximate and depend on hyperparameters such as the entropy temperature *α*, and independently trained agents do not always find the same policy (*Supplementary Information*, Text S1).

Natural extensions to this work include allowing for multi-drug treatment drugs, which can outperform single-drug treatment [5, 6] and where surveillance can inform switching or cycling [32], or more nuanced reward functions that balance competing priorities at the individual and population levels [33]. Phylodynamic methods could be integrated to infer the fitness effects of resistance from the phylogeny of sampled pathogens rather than changes in resistance frequencies through time [18, 34]. Because phylogenies carry information about the past transmission dynamics of different strains, phylodynamic methods may need fewer samples to estimate fitness than approaches based on frequency time series. Broadly, our results argue that AMR surveillance should be designed together with the management strategies it informs, because the value of surveillance ultimately depends on whether the information gained can be leveraged into better treatment decisions.

## Materials and Methods

### The epi-evolutionary model of antimicrobial resistance

Our model builds on classic epi-evolutionary models of antimicrobial resistance [35–38]. The epidemiological dynamics are captured by a standard susceptible-infected-susceptible type compartmental model (*Supplementary Information*, Table S3). Hosts are either susceptible (*X*), infected with the sensitive strain (*S*), or infected with the resistant strain (*R*). We assume that resistance mutations instantaneously convert hosts infected with sensitive strains to hosts infected with resistant strains at rate *µ*. We assume the mutation process is asymmetric and irreversible, meaning there are no back mutations.

Each infection class is further subdivided based on whether the host is untreated (*U* ) or treated (*T* ). Our base model therefore has 6 state variables corresponding to the number of hosts in each class: *X^U^* , *X^T^* , *S^U^* , *S^T^* , *R^U^* and *R^T^*(Fig. 1). Infected hosts transmit to susceptible hosts at a transmission rate *β* that depends on both the pathogen’s resistance status and the host’s treatment status, and recover from infection and return to the susceptible class at rate *ν*. The fraction of the hosts currently receiving treatment *τ* is controlled by the agent. We assume treatment is instantaneous such that the fraction of treated hosts instantly changes when the agent changes the treatment fraction.

Previous epi-evolutionary models have assumed that treatment alters the fitness of a pathogen through reducing either transmission potential or the duration of infection [36]. Here, we assume treatment differentially impacts the transmission potential of sensitive versus resistant strains. Sensitive strains are transmitted from untreated hosts at a rate *β_SU_* and from treated hosts at a rate *β_ST_* , where generally *β_ST_ < β_SU_* . The resistant strain has transmission rates *β_RU_* and *β_RT_* from untreated and treated hosts, respectively. The effects of treatment on transmission potential can be summarized in the following transmission rate matrix:

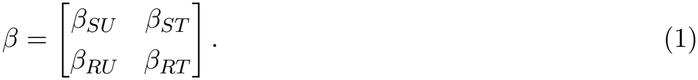

We summarize the effects of treatment on pathogen fitness using three metrics. For the sensitive strain, the fitness cost of treatment is *f_treat_*= *β_SU_ − β_ST_* . We fix *β_SU_*= 1.0 and *β_ST_* = 0.5 per unit time, such that *f_treat_* = 0.5 across all models. For the resistant strain, the fitness *benefit of resistance f_b_* = *β_RT_ − β_ST_* and the fitness *cost of resistance f_c_* = *β_SU_ − β_RU_* . In other words, the fitness benefit can be thought of as the selective advantage of the resistant strain in the treated environment, whereas the fitness cost can be thought of as the selective disadvantage of the resistant strain in the untreated environment. We vary the fitness effects *f_b_* and *f_c_* to explore optimal AMR management strategies across different pathogen fitness regimes.

We model the XSR dynamics as a continuous-time Markov chain [39] with a fixed total population size *N* = 1,000 (transition probabilities in *Supplementary Information*, Table S4), and simulate the model with the Gillespie algorithm [40]. New infections and recovered hosts keep the treatment status of the host. Treatment is reassigned only at decision times, when a fraction *τ* of each class is treated. We fix the recovery rate *ν* = 1 such that the average duration of infection is one time unit. Time is therefore measured in units of expected infectious generations.

### Comparing fitness through basic reproductive numbers

The evolutionary dynamics of resistance generally depend on the overall net fitness advantage (benefits minus costs) of the resistant strain relative to the sensitive strain at a given treatment level. We capture the net fitness of each strain by considering their strain-specific basic reproductive numbers. The *R*_0_ of each strain quantifies its potential for epidemic growth in terms of the average number of secondary infections arising from an individual infected with that strain in a completely susceptible population. The strain with the higher ℛ_0_ will outcompete the other strain [41]. Using a *next-generation matrix* [42, 43] (*Supplementary Information*, Text S2), the ℛ_0_ of the sensitive strain is

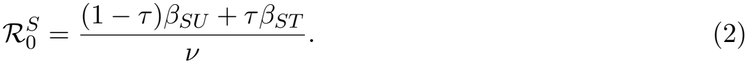

Computing ℛ_0_^R^ for the resistant strain follows by replacing *β_SU_* with *β_RU_* and *β_ST_* with *β_RT_* .

### Model 1: The XSR model as a Markov Decision Process

To find optimal treatment strategies, we translate the XSR model to a Markov Decision Process (MDP). The MDP allows us to compute the long-term expected value of any given policy. Its core elements are:

#### State space

The state of the XSR model is fully specified by the number of infected hosts *I_t_* and the frequency of resistance among them, *ρ_t_* = *R_t_/I_t_*, from which all six state variables can be determined. We assume, however, that the agent observes only *ρ_t_*, so its policy depends on the frequency of resistance alone.

#### Action space

At each decision time point *t*, the agent selects an action *a_t_* = *τ_t_* that determines what fraction of hosts are treated over the next time interval. We assume that treatment is applied equally among the *X*, *S*, and *R* categories.

#### Reward function

Previous work on managing antimicrobial resistance quantified the success of different strategies in terms of the additional number of healthy patient days or, for plants, the additional green leaf area duration [36, 44, 45]. Inspired by this work, our reward function quantifies the cumulative density of hosts or leaf tissue that remains healthy over a given interval of length Δ*t*:

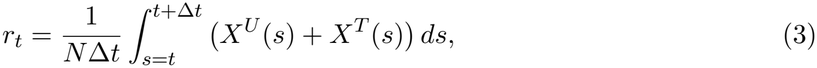

so that *r_t_ ∈* [0, 1]. We note that this reward function naturally sets up a tension between the greedy strategy of increasing treatment to prevent infections in the short-term and more conservative management strategies that seek to minimize resistance evolution to maintain treatment efficacy over longer time scales.

#### Expected value

The long-term expected value of state *s* is the expected discounted sum of future rewards,

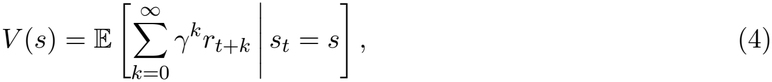

where *γ ∈*[0, 1) is the discount factor that determines the present value of future rewards.

### Model 2: The XSR model as a Partially Observed Markov Decision Process

Model 1 assumes that the agent receives perfect information about the frequency of resistance *ρ_t_*. In Model 2, the agent must instead sample infected individuals and sequence or otherwise genotype the infecting pathogen to determine its resistance status. The agent’s knowledge of the frequency of resistance is therefore represented as a *belief state* that gets updated according to how the agent samples [23, 24].

#### State space

The agent’s knowledge about the frequency of resistance is represented by a belief state *b_t_*, a probability distribution over a discrete grid of *L* = 21 possible resistance frequencies 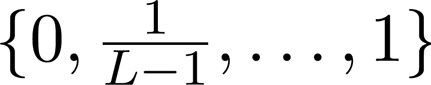. The belief *b_t_*(*ρ_i_*) = *p*(*ρ_t_* = *ρ_i_ | y*_1:*t*_) gives the probability that the true frequency of resistance is *ρ_i_* given the sequence of observations *y*_1:*t*_. At the start of each episode the belief is initialized as a uniform distribution.

#### Action space

At each decision time, the agent makes two actions that are assumed to be independent of one another. As before, the first action *a_t_^treat^ ∈* [0, 1] determines what fraction of hosts are treated over the next time interval. The second action determines what fraction of infected hosts, *a_t_^surveil^*, are sampled as part of genomic surveillance at the end of that interval. Because the most valuable sampling fractions can be small, the policy chooses surveillance actions on a logarithmic scale between 10*^−^*^4^ and 1 (*Supplementary Information*, Text S2).

#### Observation function

At the end of each decision interval the agent samples *n_t_*_+1_ = round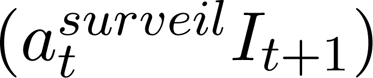 infected hosts, where *I_t_*_+1_ is the number of infected hosts at that time. The number of resistant pathogens observed in the sample, *y_t_*_+1_, follows a binomial distribution, *y_t_*_+1_ *∼* Binomial(*n_t_*_+1_*, ρ_t_*_+1_) (*Supplementary Information*, Text S2).

#### Belief state updates

The belief is updated after each decision interval using a grid-based Bayes filter [46, 47], the discrete form of the POMDP belief update [23, 48], which consists of a prediction step and a correction step. In the prediction step, we account for change in the frequency of resistance between observations by modeling *ρ* as a discretized Gaussian random walk [49] with transition kernel *Q* and standard deviation *σ_d_* = 0.05 per decision interval (*Supplementary Information*, Text S2):

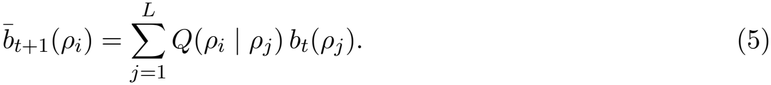

In the correction step, the new observation *y_t_*_+1_ updates the predicted belief according to Bayes’ rule:

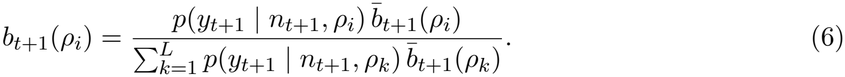

When no hosts are sampled (*n_t_*_+1_ = 0), the observation carries no information and *b_t_*_+1_ = *b̄_t_*_+1_. The random-walk kernel is a deliberately simple approximation of the resistance dynamics that allows the belief to become less certain between observations and to track changes in resistance (*Supplementary Information*, Text S2).

#### Reward function

We continue to quantify rewards in terms of healthy host days (see Model 1). We now also consider a cost 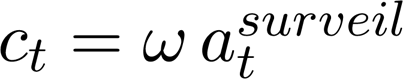 of surveillance, which increases in proportion to the sampling fraction, where *ω* is the cost of sampling all infected hosts relative to the reward received if the entire population remained healthy for one decision interval. For example, *ω* = 0.1 means that sampling every infected host costs 10% of the reward received if the entire population remained healthy. The net reward is then 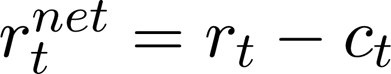

### Model 3: The XSR POMDP with inferred fitness effects

Because the evolutionary dynamics of resistance will depend on the trade-off between the fitness costs and benefits of resistance, we generally expect the optimal treatment strategy will depend on these fitness effects. Yet, in most real-world settings, the fitness effects of resistance are unknown. We therefore consider another POMDP model in which the fitness cost of resistance *f_c_* is a random unobserved variable which the agent can infer from the population dynamics of resistance as observed through surveillance.

#### State space

In addition to the belief state about the frequency of resistance, the agent now has a belief state about the fitness cost of resistance based on the sequence of observations *y*_1:*t*_, *b*(*f_c_*) = *p*(*f_c_ | y*_1:*t*_). We represent this belief as a discrete distribution over *L* = 21 evenly spaced values of *f_c_* between 0 and 1, to match the grid used for the belief about the frequency of resistance. The action space and observation function are the same as in Model 2.

#### Belief state updates

At each decision time point, the agent updates its belief about the fitness cost *f_c_* based on the observed change in the frequency of resistance over the preceding time interval. As is common in genomic epidemiology, the relative fitness of the resistant genotype is inferred assuming a model of logistic growth [25, 26]. The type-specific growth rates of the sensitive and resistant strains are:

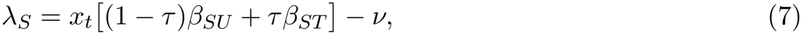

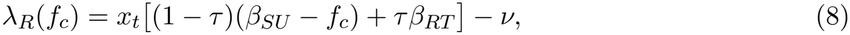

where *x_t_* is the fraction of hosts uninfected and *τ* the treatment level at the start of the interval. The fitness cost enters *λ_R_* through *β_RU_* = *β_SU_ − f_c_*. Under logistic growth, the predicted frequency of resistance at the next decision time is

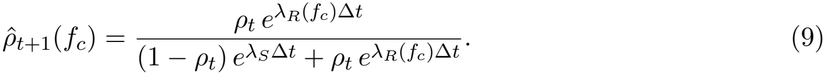

The agent then updates its belief about *f_c_* by Bayes’ rule, using the binomial likelihood of observing *y_t_*_+1_ resistant pathogens out of *n_t_*_+1_ sampled given *ρ̂_t_*_+1_(*f_c_*) (*Supplementary Information*, Text S2).

### Reinforcement Learning

We use reinforcement learning (RL) to learn optimal treatment strategies under perfect information (Model 1) and to jointly learn optimal surveillance and treatment strategies under imperfect information (Models 2 and 3). Because the action space is continuous and, in the POMDPs, two-dimensional, we use Soft Actor-Critic (SAC), an off-policy actor-critic algorithm designed for continuous control [50]. SAC simultaneously trains an *actor*, which learns a stochastic policy mapping states to a distribution over actions, and *critics*, which learn the expected long-term reward (Q-value) of taking each action in each state. SAC also rewards the policy for maintaining high entropy or randomness in its chosen actions, weighted by a temperature parameter *α*, which encourages exploration and tends to stabilize training. We follow the original formulation of Haarnoja et al. [50], with one actor network, two Q-value networks, a state-value network, and a target value network.

In Model 1, the input to all networks is the frequency of resistance *ρ_t_*. In Model 2, the input is the belief state *b_t_*, a vector of 21 probabilities over the discretized values of *ρ*. In Model 3, the inputs are two belief states, each a vector of 21 probabilities over the discretized values of *ρ* or *f_c_*. The actor outputs a separate Gaussian distribution for each action, so each action policy is parameterized independently. Network architecture and training details are given in *Supplementary Information*, Text S2.

### Training and Evaluation

Each training episode starts a new stochastic simulation with the initial resistant fraction and fraction of susceptible hosts drawn uniformly between 0 and 1, and lasts 200 time units with a decision every 5 time units. *γ* is applied per decision step (*γ* = 0.8 unless stated otherwise; Model 1 was also trained with *γ* from 0 to 0.99). Agents were trained for 500 episodes (Models 1 and 2) or 1,000 episodes (Model 3), in five independent replicates per parameter combination. Each learned policy was evaluated deterministically on the same 100 seeded simulations as the optimal fixed treatment level, and differences were summarized as means with 95% confidence intervals. In Model 3, the fixed treatment uses the optimal fixed level for each epidemic’s true *f_c_*. Training, evaluation and hyperparameter details are given in *Supplementary Information*, Text S2 and Table S5.

### Value Iteration

To check whether the policies learned by SAC are optimal, we independently optimized the treatment policy under Model 1 by value iteration using the same stochastic XSR model, estimating transitions and expected rewards by simulation (sample average approximation; [51]). Because the dynamics of *ρ* depend on the fraction of uninfected hosts *x*, value iteration used the two-dimensional state (*x, ρ*). This gives the optimal policy with full information, against which the SAC agents, which observe only *ρ*, can be compared. Value iteration with *γ* = 0.8 was run to convergence. Because several treatment levels could have nearly equal Q-values, we identified in each state the actions that could not be distinguished from the optimal action at 95% confidence [52], and report the lowest such treatment level as optimal. Discretization and simulation details, and a comparison of the returns of value iteration and SAC, are given in *Supplementary Information*, Text S2 and Table S6.

## Data Availability

All code used to simulate the model, train and evaluate the agents, and produce the figures is available in a public repository https://github.com/mbursell/AMR_RL upon publication. This study did not generate new data.

## Acknowledgments

DAR was partially supported through the Research Capacity Fund (HATCH) project award 7003207 from the U.S. Department of Agriculture’s National Institute of Food and Agriculture. We would like to thank Zachary Brown, Cristina Lanzas, Maria Mayorga and Osman Ozaltin at NC State for their helpful suggestions on this work.

