## Supplemental Information for "When does surveillance pay off for managing the spread of antimicrobial resistance?"

Corresponding author: David A. Rasmussen. E-mail: drasmus@ncsu.edu


#### This PDF file includes:

Supporting text (Text S1 and S2)
Figs. S1 to S2
Tables S1 to S6
SI References

### Supporting Text

#### Text S1. Variability across independently trained agents

**Effect of the discount factor (Model 1).** When future rewards are weighted more heavily, dynamic treatment becomes more valuable (Table S1). When the cost of resistance is low ($f_c = 0.2$, $f_b = 0.8$), the agent treats less at $\gamma \geq 0.9$ (0.07–0.09 instead of 0.19) and earns about 8–9% more than the fixed strategy. When the cost of resistance is high ($f_c = 0.8$, $f_b = 0.2$), the treat-then-stop strategy is learned by one of the five replicates at $\gamma = 0.6$ and two at $\gamma = 0.8$–$0.95$, and these replicates earn 54–67% more than the fixed strategy, whereas the others earn about the same. Finding this strategy appears to depend on exploration during the random warm-up episodes.

**Discovery of the treat-then-stop strategy (Model 1).** At high fitness cost ($f_c = 0.8$, $f_b = 0.2$), replicates that learned the treat-then-stop strategy cleared the infection in 72–100 of 100 evaluation simulations and earned 0.85–0.92, whereas the remaining replicates earned 0.55–0.57. Reward variability across replicates was therefore much larger at $\gamma \geq 0.6$ (SD $= 0.16$–$0.21$) than at $\gamma \leq 0.4$ (SD $\leq 0.006$). At $\gamma \leq 0.95$, every replicate that found the strategy had encountered infection clearance during its random warm-up episodes, and no replicate without such episodes found it. At $\gamma = 0.99$, replicates found the strategy without such episodes, but training was less stable: one replicate learned the strategy only partially (reward 0.69), and another collapsed to 0.44, below the fixed strategy.

**An agent that relied on exploration to sample (Model 2, $\omega = 0.2$).** At sampling cost $\omega = 0.2$ ($f_c = 0.2$, $f_b = 0.8$), one of the five agents earned less than the optimal fixed treatment (net gain $-0.011$; 95% interval $-0.013$ to $-0.009$), whereas the other four gained $+0.002$ to $+0.004$. During training, this agent performed as well as the others (mean reward 0.374 over the last 100 training episodes) and sampled about 0.7% of infected individuals on average, because its stochastic policy often drew larger sampling fractions. Evaluated deterministically, using the mean of its action distribution, it sampled only about 0.08% of infected individuals, including at the start of each episode, when the other agents sampled 2–20 times more. Its belief about resistance therefore stayed nearly uninformative: the normalized entropy of its belief exceeded 0.9 at 76% of decisions (3–8% for the other agents), and the mean absolute error of its belief was 0.46 (0.20–0.27 for the other agents). Believing resistance to be common when the true resistant fraction was low (about 0.17 late in episodes), it treated at about 0.11, below the optimal fixed level of 0.2, and so earned less than the fixed strategy. More generally, all agents sampled less in deterministic evaluation than during training, because evaluation removes the random variation in the surveillance action.

#### Text S2. Extended methods

**Model parameters and stochastic simulation.** Model parameters are defined in Table S3. We model the XSR dynamics as a continuous-time Markov chain [1]. Let $\mathbf{Z}(t)$ denote the number of hosts in each class at time $t$, with fixed total population size $N$, and $\mathbf{z} = (x^U, x^T, s^U, s^T, r^U, r^T)$ a particular value of $\mathbf{Z}(t)$. In a small interval $\Delta t$, at most one event occurs, with the transition probabilities given in Table S4. New infections and recovered hosts keep the treatment status of the host, and mutation is irreversible.

**Next-generation matrix.** To compute the $\mathcal{R}_0$ for either strain, we can construct a *next-generation matrix* that determines how many newly infected individuals arise from untreated and treated infections each generation [2, 3]. We consider the construction of this matrix for the sensitive strain here, but the construction would follow an identical pattern for the resistant strain. The next-generation matrix is given by:

$$K = \frac{1}{\nu} \begin{bmatrix} \beta_{SU}(1-\tau) & \beta_{ST}(1-\tau) \\ \beta_{SU}\,\tau & \beta_{ST}\,\tau \end{bmatrix}, \tag{S1}$$

where the $ij$-th element of $K$ gives the expected number of new infections in state $i$ arising from one infected individual in state $j$, with $j = 1$ untreated and $j = 2$ treated. $\mathcal{R}_0^S$ is the dominant eigenvalue of $K$ [2]. Because $K$ has rank one ($\det K = 0$), its dominant eigenvalue equals its trace, giving

$$\mathcal{R}_0^S = \operatorname{trace} K = \frac{(1-\tau)\beta_{SU} + \tau\beta_{ST}}{\nu}. \tag{S2}$$

**Surveillance action (Models 2 and 3).** Because the most valuable sampling fractions can be small, the policy chooses surveillance actions on a logarithmic scale: its raw output $u_t \in [0, 1]$ is mapped to the sampled fraction

$$a_t^{surveil} = s_{\min}^{1-u_t}, \tag{S3}$$

so that sampling fractions are spaced evenly on a log scale between $s_{\min} = 10^{-4}$ (at $u_t = 0$) and $1$ (at $u_t = 1$). This gives the agent fine control over small sampling fractions. The surveillance cost and the sample size are both computed from the sampled fraction $a_t^{surveil}$, not from $u_t$. Sampling fractions small enough that $n_{t+1}$ rounds to zero correspond to no sampling.

**Observation function.** The number of resistant pathogens observed in a sample of $n_{t+1}$ infected hosts follows a binomial distribution:

$$o(y_{t+1}) = p(y_{t+1} \mid n_{t+1}, \rho_{t+1}) = \binom{n_{t+1}}{y_{t+1}} \rho_{t+1}^{y_{t+1}} (1 - \rho_{t+1})^{n_{t+1} - y_{t+1}}. \tag{S4}$$

**Belief state updates (Models 2 and 3).** In the prediction step of the Bayes filter, the transition kernel

$$Q(\rho_i \mid \rho_j) = \frac{\exp\left[-(\rho_i - \rho_j)^2 / 2\sigma_d^2\right]}{\sum_{k=1}^{L} \exp\left[-(\rho_k - \rho_j)^2 / 2\sigma_d^2\right]} \tag{S5}$$

is normalized over the grid, and $\sigma_d = 0.05$ is the standard deviation of the drift per decision interval. All updates are computed in log space for numerical stability.

The random-walk kernel is a deliberately simple approximation of the resistance dynamics: it is symmetric and does not depend on the treatment level, so it does not capture the directional effect of selection on $\rho$. It allows the belief to become less certain between observations and to track changes in resistance, and it prevents the belief from collapsing permanently onto a single value. Because the kernel is truncated at $\rho = 0$ and $\rho = 1$, repeated prediction steps without observations also pull beliefs concentrated near the boundaries toward intermediate values. Finally, because the true frequency of resistance is continuous while the belief is defined on a grid with spacing 0.05, the belief is necessarily an approximation of $\rho_t$. The standard deviation of the drift, $\sigma_d = 0.05$, is equal to the grid spacing.

**Fitness-cost belief update (Model 3).** Given the predicted frequency of resistance $\hat{\rho}_{t+1}(f_c)$ under logistic growth (*Materials and Methods*), the likelihood of observing $y_{t+1}$ resistant pathogens out of $n_{t+1}$ sampled is

$$L(y_{t+1} \mid f_c) = \binom{n_{t+1}}{y_{t+1}} \, \hat{\rho}_{t+1}^{\,y_{t+1}} \left(1 - \hat{\rho}_{t+1}\right)^{n_{t+1} - y_{t+1}}, \tag{S6}$$

and the agent updates its belief about $f_c$ by Bayes' rule:

$$b'(f_c) = \frac{L(y_{t+1} \mid f_c)\, b(f_c)}{\sum_{f' \in \vec{f}_c} L(y_{t+1} \mid f')\, b(f')}. \tag{S7}$$

**Network inputs and outputs.** The actor outputs a separate Gaussian mean and log standard deviation for each action (treatment only in Model 1; treatment and surveillance in the POMDPs), so each action policy is parameterized independently. Sampled actions are squashed onto $[0, 1]$ with $a = (\tanh(z) + 1)/2$; for surveillance in the POMDPs, this squashed action is the raw output $u_t$, which is then mapped to the sampled fraction $a_t^{surveil}$.

**Network architecture.** All networks are fully connected with ReLU activations in their hidden layers and linear output layers. The actor passes the state through two shared hidden layers of 16 and 32 neurons, followed by a separate hidden layer of 32 neurons for each output head. Each Q-network processes the state through two hidden layers (16 and 32 neurons) and the action through one hidden layer (32 neurons), then concatenates them and passes the result through two further hidden layers of 32 neurons. The value and target value networks each have three hidden layers of 32 neurons.

**Training.** In all models, the agent makes a decision every 5 time units over an episode of 200 time units (40 decisions per episode). Step rewards are normalized by population size and step length, so each step reward is the average fraction of healthy hosts over that step. During the first 50 episodes, the agent chooses actions uniformly at random in a warm-up phase, and no network updates are made. After each subsequent episode, we perform two gradient updates per decision step collected in that episode, and the target network is soft-updated after every gradient update. The replay buffer holds 10,000 transitions. All networks are trained with the Adam optimizer [4]. $\gamma$ is applied per decision step, so a discount factor $\gamma$ corresponds to an effective horizon of $1/(1-\gamma)$ steps (for example, 5 steps, or 25 infectious generations, at $\gamma = 0.8$). Model 1 was trained with $\gamma \in \{0, 0.2, 0.4, 0.6, 0.8, 0.9, 0.95, 0.99\}$ (Table S1). Model 1 and 2 agents were trained for 500 episodes, by which point the episode reward and learned policy had stabilized; Model 3 agents were trained for 1,000 episodes because a single agent must perform well across many fitness costs. The $\gamma$ sweep (Model 1), the sampling-cost sweeps (Models 2 and 3) and the fitness grid (Model 2) each had five replicates per combination.

**Evaluation.** Each learned policy was evaluated deterministically, using the mean of the actor's action distribution rather than a random sample, on the same set of 100 seeded stochastic simulations, with the same initial values for the prevalence of resistance and the fraction of susceptible hosts as the optimal fixed treatment strategy. In Model 2 the fixed treatment uses no surveillance and pays no sampling cost. In Model 3, we compared the two belief state model to a version that does not have the second belief state for $f_c$. For the analysis across fitness regimes, we trained Model 2 at every combination of $f_c$ and $f_b$ in $\{0, 0.2, 0.4, 0.6, 0.8\}$ with $\omega = 0.01$.

**Hyperparameter selection.** Rather than tuning the temperature $\alpha$ automatically during training, we kept it fixed. For each model and combination of fitness effects, we trained agents across a range of $\alpha$ values and selected the best-performing value, which was $5 \times 10^{-3}$ for $(f_c, f_b) = (0.2, 0.8)$ and $(0.8, 0.2)$ and $10^{-4}$ for $(0.2, 0.2)$ in Model 1 (Table S5). We tuned the learning rate (shared by all networks), the target smoothing coefficient, and the batch size using Optuna [5]. The search covered learning rates from $10^{-4}$ to $10^{-3}$ (log scale), smoothing coefficients from 0.001 to 0.02, and batch sizes of 64, 128, and 256, and each of 132 trials was scored by its mean reward over the last 100 training episodes. The selected values performed similarly well across Models 1–3 (Table S5), so we used the same values for all models.

**Value iteration.** We discretized $x$ into 7 values (0.30–0.60) and $\rho$ into 31 values (every 0.05, with additional values near 0 and 1). Actions were 21 treatment levels $\tau \in \{0, 0.05, \ldots, 1\}$. For each state–action pair, we simulated 300 decision intervals ($\Delta t = 5$, $N = 1{,}000$), using the same random seeds for every treatment level. We recorded the reward $r_t$ and the next state, and interpolated $V(s)$ linearly between grid points. Value iteration with $\gamma = 0.8$ was run to convergence. Because several treatment levels could have nearly equal Q-values $q(s, a)$, we identified in each state the actions that could not be distinguished from the optimal action at 95% confidence, using the screening procedure of Nelson et al. [6]. We report the lowest treatment level as optimal, so the policy uses no more treatment than yields a measurable benefit. A single optimal treatment level was identified in every state when $f_c = f_b = 0.2$ and in 83% of states when $f_c = 0.8$ and $f_b = 0.2$; when $f_b = 0.8$ and $f_c = 0.2$, a median of 9 levels were indistinguishable from the optimal. The resulting policy was evaluated on the same 100 seeded simulations as the agents, and its discounted return was compared with the agents' and with the optimal fixed treatment level (Table S6).

### Supporting Figures

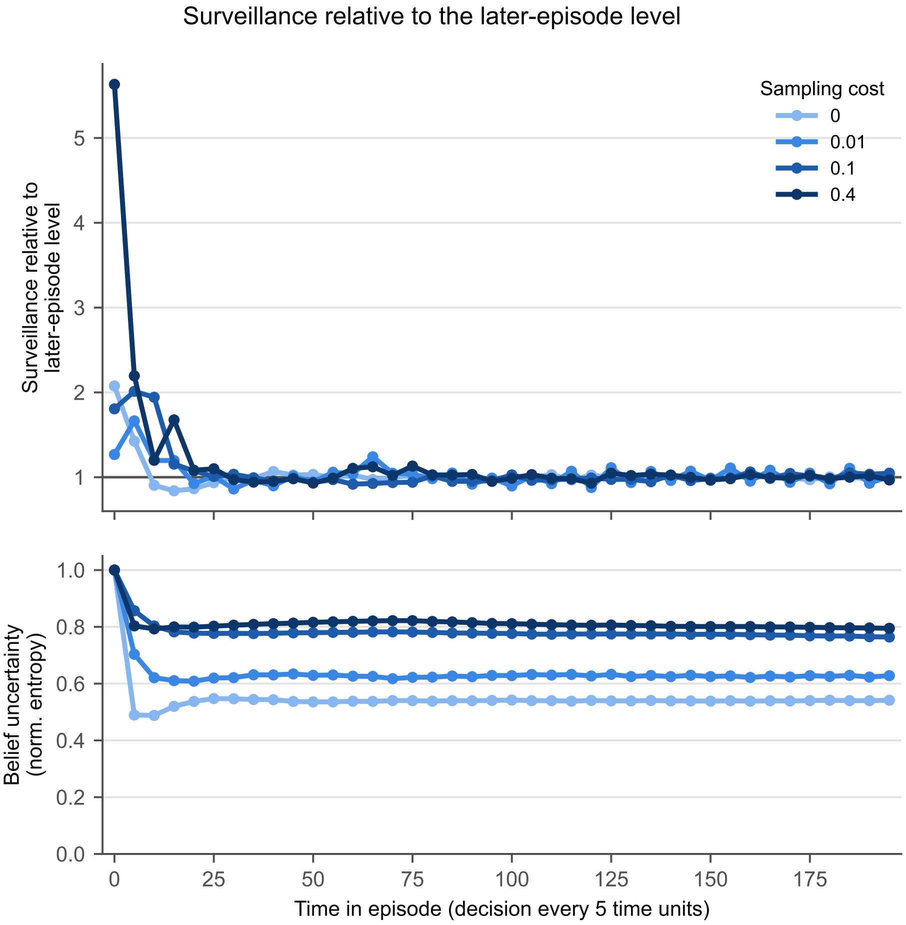


**Fig. S1. Model 2 surveillance over the course of an episode ($f_c = 0.2$, $f_b = 0.8$).** Every episode starts from a uniform belief about the resistant fraction, so the first decision shows how the learned policy responds to maximal uncertainty. Top: surveillance at each decision, relative to the same agent's level later in the episode (mean over decisions at $t \geq 100$), averaged over five independently trained agents; one line per sampling cost $\omega$. Bottom: normalized Shannon entropy of the belief the decision was made from, averaged over agents. Surveillance is highest at the first decision or two and then settles to its later level, most strongly at the highest sampling cost. Decisions are made every 5 time units; policies were evaluated deterministically on 100 seeded simulations.

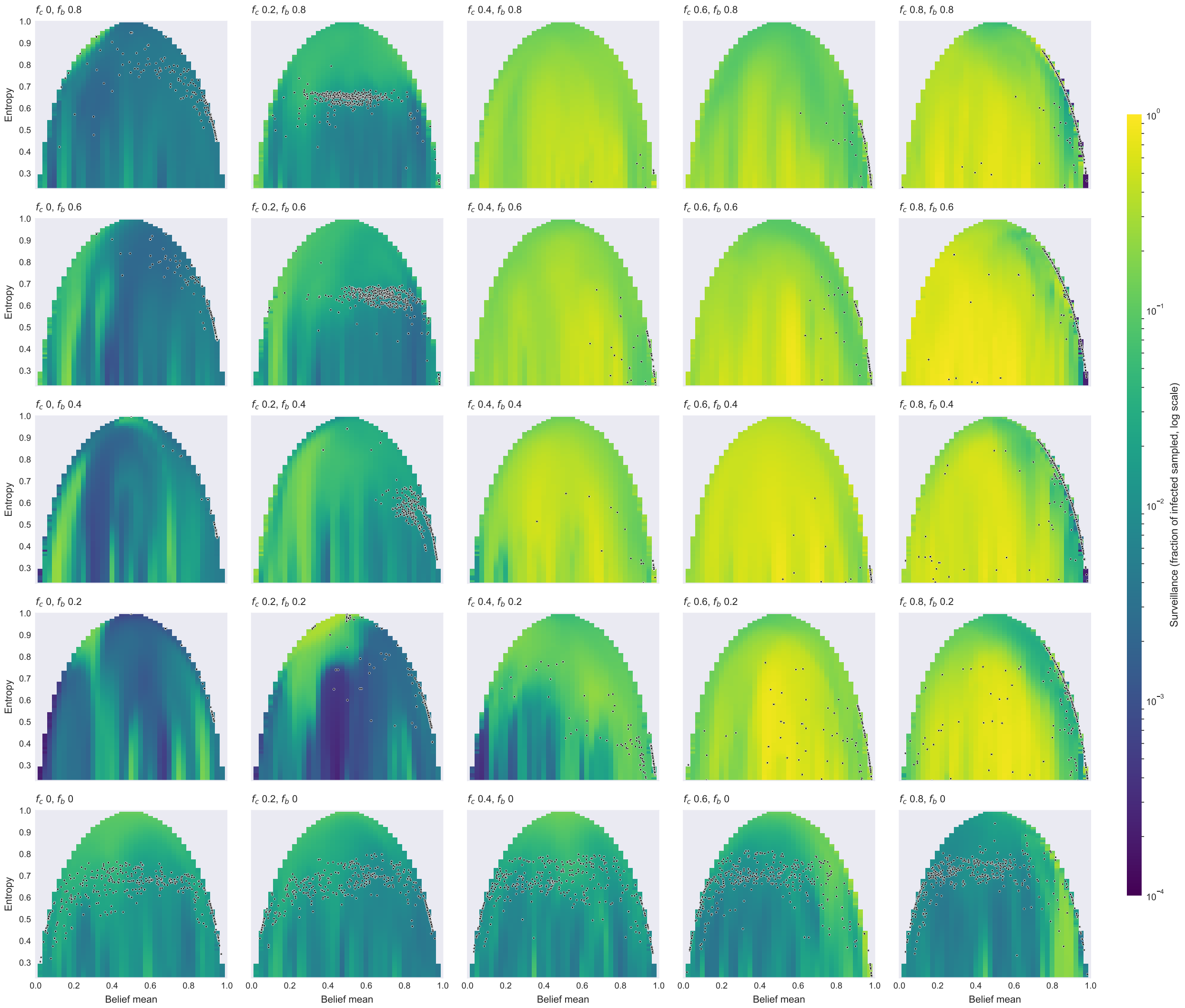


**Fig. S2. Model 2 learned surveillance as a function of the belief mean and belief entropy across fitness costs and benefits of resistance.** Surveillance (fraction of infected individuals sampled; color, one logarithmic scale shared by all panels) of the trained agents ($\omega = 0.01$) for beliefs with a given mean (horizontal axis; the agent's best estimate of the resistant fraction $\rho$) and a given uncertainty (vertical axis; Shannon entropy of the belief, normalized to $[0, 1]$). Columns show the fitness cost of resistance ($f_c$) and rows the fitness benefit ($f_b$). Each trained policy was queried (deterministic action) on Beta-distributed beliefs with mean from 0.025 to 0.975 in steps of 0.025 and concentration from 2 to 3000 on a logarithmic grid, discretized onto the 21-point grid about $\rho$. Values are means over five independently trained agents. Blank regions are combinations of mean and entropy that these beliefs cannot reach; entropy values below 0.23 are not shown. Black dots are beliefs held by the agents in evaluation (400 randomly chosen decisions after the first, pooled over the five agents); beliefs below the plotted entropy range are not shown. The lowest color value, $10^{-4}$, is the smallest surveillance level the policy can choose.

### Supporting Tables

**Table S1. Performance of fixed versus dynamic treatment strategies (Model 1).** Results are shown for each combination of the fitness cost ($f_c$) and fitness benefit ($f_b$) of resistance across discount factors ($\gamma$). For each combination, SAC was trained in five independent replicates. Each learned policy was evaluated on the same set of 100 seeded stochastic simulations, each lasting 200 time units (infectious generations) with a treatment decision every 5 time units. Rewards are undiscounted time-averaged step rewards, which equal the average fraction of healthy individuals through time, so they can be compared across $\gamma$ values. Dynamic reward is the mean reward under the learned dynamic policy, averaged across replicates. Dynamic reward SD is the standard deviation of the five replicates' mean rewards. Fixed reward is the mean reward under the fixed treatment level that is optimal at equilibrium (fixed treatment), evaluated on the same simulations. Dynamic/Fixed treatment is the time-averaged treatment level under the learned policy, averaged across replicates.

| $f_c$ | $f_b$ | $\gamma$ | Dynamic reward | Dynamic reward SD | Fixed reward | Dynamic treatment | Fixed treatment |
|---|---|---|---|---|---|---|---|
| 0.2 | 0.2 | 0.00 | 0.474 | 0 | 0.474 | 1.000 | 1.000 |
| 0.2 | 0.2 | 0.20 | 0.474 | 0 | 0.474 | 1.000 | 1.000 |
| 0.2 | 0.2 | 0.40 | 0.474 | 0 | 0.474 | 1.000 | 1.000 |
| 0.2 | 0.2 | 0.60 | 0.474 | 0 | 0.474 | 1.000 | 1.000 |
| 0.2 | 0.2 | 0.80 | 0.474 | 0 | 0.474 | 1.000 | 1.000 |
| 0.2 | 0.2 | 0.90 | 0.474 | 0 | 0.474 | 1.000 | 1.000 |
| 0.2 | 0.2 | 0.95 | 0.474 | 0 | 0.474 | 1.000 | 1.000 |
| 0.2 | 0.2 | 0.99 | 0.474 | 0 | 0.474 | 1.000 | 1.000 |
| 0.2 | 0.8 | 0.00 | 0.369 | $5.153 \times 10^{-5}$ | 0.368 | 0.191 | 0.200 |
| 0.2 | 0.8 | 0.20 | 0.370 | $2.711 \times 10^{-4}$ | 0.368 | 0.190 | 0.200 |
| 0.2 | 0.8 | 0.40 | 0.370 | $2.206 \times 10^{-4}$ | 0.368 | 0.190 | 0.200 |
| 0.2 | 0.8 | 0.60 | 0.370 | $1.353 \times 10^{-4}$ | 0.368 | 0.191 | 0.200 |
| 0.2 | 0.8 | 0.80 | 0.370 | $1.251 \times 10^{-4}$ | 0.368 | 0.191 | 0.200 |
| 0.2 | 0.8 | 0.90 | 0.401 | $1.196 \times 10^{-3}$ | 0.368 | 0.065 | 0.200 |
| 0.2 | 0.8 | 0.95 | 0.400 | $4.231 \times 10^{-3}$ | 0.368 | 0.071 | 0.200 |
| 0.2 | 0.8 | 0.99 | 0.396 | $1.447 \times 10^{-2}$ | 0.368 | 0.086 | 0.200 |
| 0.8 | 0.2 | 0.00 | 0.559 | $2.684 \times 10^{-3}$ | 0.551 | 0.795 | 0.800 |
| 0.8 | 0.2 | 0.20 | 0.561 | $5.254 \times 10^{-3}$ | 0.551 | 0.796 | 0.800 |
| 0.8 | 0.2 | 0.40 | 0.559 | $4.271 \times 10^{-3}$ | 0.551 | 0.795 | 0.800 |
| 0.8 | 0.2 | 0.60 | 0.632 | $1.631 \times 10^{-1}$ | 0.551 | 0.817 | 0.800 |
| 0.8 | 0.2 | 0.80 | 0.681 | $1.654 \times 10^{-1}$ | 0.551 | 0.778 | 0.800 |
| 0.8 | 0.2 | 0.90 | 0.695 | $1.824 \times 10^{-1}$ | 0.551 | 0.836 | 0.800 |
| 0.8 | 0.2 | 0.95 | 0.704 | $1.977 \times 10^{-1}$ | 0.551 | 0.835 | 0.800 |
| 0.8 | 0.2 | 0.99 | 0.700 | $2.084 \times 10^{-1}$ | 0.551 | 0.745 | 0.800 |

**Table S2. Value of surveillance and dynamic treatment under partial information ($f_c = 0.2$, $f_b = 0.8$).** For each sampling cost $\omega$, SAC was trained in five independent replicates, and each learned strategy was compared with the optimal fixed treatment level without surveillance (0.2; mean reward 0.368) on the same 100 seeded stochastic simulations. Surveillance level is the mean fraction of infected individuals sampled, averaged across replicates. Cost is what the learned strategy pays for sampling ($\omega \times$ surveillance level). Net gain is the learned strategy's mean net reward (reward minus cost) minus that of the fixed strategy; the mean and standard deviation across replicates. Replicates ahead / behind is the number of replicates whose net gain was positive / negative; all five were ahead at every sampling cost except $\omega = 0.2$, where four of five were ahead and the mean net gain was close to zero. All rewards and costs are per decision interval, in units of the fraction of the population kept healthy (as in Table S1); for example, a net gain of 0.0025 means an additional 0.25% of the population healthy on average.

| Sampling cost $\omega$ | Surveillance level | Cost | Net gain (mean $\pm$ SD) | Replicates ahead / behind |
|---|---|---|---|---|
| 0 | 0.037 | 0.0000 | $0.0022 \pm 0.0004$ | 5 / 0 |
| 0.001 | 0.026 | 0.0000 | $0.0025 \pm 0.0004$ | 5 / 0 |
| 0.003 | 0.025 | 0.0001 | $0.0019 \pm 0.0002$ | 5 / 0 |
| 0.01 | 0.015 | 0.0001 | $0.0024 \pm 0.0002$ | 5 / 0 |
| 0.03 | 0.007 | 0.0002 | $0.0031 \pm 0.0017$ | 5 / 0 |
| 0.1 | 0.003 | 0.0003 | $0.0024 \pm 0.0011$ | 5 / 0 |
| 0.2 | 0.002 | 0.0003 | $-0.0001 \pm 0.0064$ | 4 / 1 |
| 0.4 | 0.001 | 0.0005 | $0.0031 \pm 0.0014$ | 5 / 0 |

**Table S3. XSR and MDP model parameters.**

| Parameter | Definition | Parameter | Definition |
|---|---|---|---|
| $X$ | Number of uninfected hosts | $f_b$ | Fitness benefit of resistance |
| $S$ | Number of sensitive infected hosts | $f_c$ | Fitness cost of resistance |
| $R$ | Number of resistant infected hosts | $\rho$ | Frequency of resistance |
| $I$ | Total number of infected hosts | $\tau$ | Treatment fraction |
| $N$ | Total population size | $s_t$ | State at time $t$ |
| $\mathbf{Z}(t)$ | Number of hosts in each class at time $t$ | $a_t$ | Action taken at time $t$ |
| $\bullet^U$ | Untreated host state | $r_t$ | Reward received at time $t$ |
| $\bullet^T$ | Treated host state | $\Delta t$ | Time between decisions |
| $h$ | Host treatment status, $h \in \{U, T\}$ | $\gamma$ | Discount factor on future rewards |
| $\beta_{ij}$ | Transmission rate of strain $i$ from hosts with treatment status $j$ | $V(s)$ | Expected value of being in state $s$ |
| $\nu$ | Recovery rate | $q(s, a)$ | Expected value of taking action $a$ from state $s$ |
| $\mu$ | Resistance mutation rate | $b(s)$ | Belief about probability of state $s$ |

**Table S4. Transition probabilities $\mathrm{Prob}\{\Delta\mathbf{Z}(t) \mid \mathbf{Z}(t) = \mathbf{z}\}$ for host treatment status $h \in \{U, T\}$.**

| Event | Change in state | Probability |
|---|---|---|
| Sensitive transmission | $\Delta X^h = -1,\ \Delta S^h = +1$ | $(\beta_{SU} s^U + \beta_{ST} s^T)\, x^h \Delta t / N$ |
| Resistant transmission | $\Delta X^h = -1,\ \Delta R^h = +1$ | $(\beta_{RU} r^U + \beta_{RT} r^T)\, x^h \Delta t / N$ |
| Sensitive recovery | $\Delta S^h = -1,\ \Delta X^h = +1$ | $\nu s^h \Delta t$ |
| Resistant recovery | $\Delta R^h = -1,\ \Delta X^h = +1$ | $\nu r^h \Delta t$ |
| Resistance mutation | $\Delta S^h = -1,\ \Delta R^h = +1$ | $\mu s^h \Delta t$ |

**Table S5. SAC hyperparameters and training settings.** Values marked $^\dagger$ were selected by hyperparameter search; the temperature $\alpha$ was selected separately for each model and combination of fitness effects (Text S2).

| | Model 1 | Model 2 | Model 3 |
| --- | --- | --- | --- |
| Learning rate$^\dagger$ | $6 \times 10^{-4}$ | $6 \times 10^{-4}$ | $6 \times 10^{-4}$ |
| Target smoothing coefficient$^\dagger$ | 0.005 | 0.005 | 0.005 |
| Batch size$^\dagger$ | 256 | 256 | 256 |
| Temperature $\alpha$ | $10^{-4}$ or $5 \times 10^{-3}$ | $5 \times 10^{-3}$ | $5 \times 10^{-3}$ |
| Discount factor $\gamma$ | 0 to 0.99 | 0.8 | 0.8 |
| Training episodes (random-action warm-up) | 500 (50) | 500 (50) | 1,000 (50) |
| Gradient updates per decision step | 2 | 2 | 2 |
| Replay buffer size | 10,000 | 10,000 | 10,000 |
| Decision interval / episode length | 5 / 200 | 5 / 200 | 5 / 200 |
| Belief grid (states) | — | 21 | 21 |
| Drift standard deviation $\sigma_d$ | — | 0.05 | 0.05 |

**Table S6. Value iteration and SAC policies evaluated on the same simulations.** Discounted return (mean $\pm$ SE) over the 100 seeded evaluation simulations ($T = 200$, $\Delta t = 5$, $\gamma = 0.8$). Difference from SAC is paired over simulations. VI: value iteration using both the fraction of uninfected hosts and the frequency of resistance; VI least is the lowest treatment fraction not distinguishable from the best at 95% confidence (the policy shown in main text Fig. 3), and VI best is the treatment fraction with the highest estimated value. Fixed: the best constant treatment fraction (in parentheses). Mean treatment and mean resistance are the treatment fraction and the frequency of resistance averaged over all decision steps.

| Policy | Discounted return | Difference from SAC | Mean treatment | Mean resistance |
| --- | --- | --- | --- | --- |
| $f_c = 0.2, f_b = 0.2$ | | | | |
| SAC | $2.421 \pm 0.007$ | — | 1.00 | 0.98 |
| VI least | $2.421 \pm 0.007$ | $0.000 \pm 0.000$ | 1.00 | 0.98 |
| VI best | $2.421 \pm 0.007$ | $0.000 \pm 0.000$ | 1.00 | 0.98 |
| Fixed (1.0) | $2.421 \pm 0.007$ | $0.000 \pm 0.000$ | 1.00 | 0.98 |
| $f_c = 0.8, f_b = 0.2$ | | | | |
| SAC | $3.167 \pm 0.049$ | — | 0.88 | 0.29 |
| VI least | $3.414 \pm 0.031$ | $+0.246 \pm 0.043$ | 0.91 | 0.18 |
| VI best | $3.442 \pm 0.028$ | $+0.275 \pm 0.039$ | 0.91 | 0.17 |
| Fixed (0.8) | $2.730 \pm 0.003$ | $-0.437 \pm 0.049$ | 0.80 | 0.63 |
| $f_c = 0.2, f_b = 0.8$ | | | | |
| SAC | $1.867 \pm 0.004$ | — | 0.19 | 0.54 |
| VI least | $1.866 \pm 0.005$ | $0.000 \pm 0.003$ | 0.18 | 0.42 |
| VI best | $1.856 \pm 0.006$ | $-0.011 \pm 0.005$ | 0.05 | 0.98 |
| Fixed (0.2) | $1.842 \pm 0.002$ | $-0.024 \pm 0.004$ | 0.20 | 0.63 |
